# Evaluating the pre-clinical utility of zebrafish scales for modelling cellular and genetic determinants of human skeletal health

**DOI:** 10.64898/2026.12.07.771294

**Authors:** Kaitlyn A Flynn, Rabia Sevil, Nilabhra R Das, Jason da Silva, Benjamin H Mullin, Yuandan Zhang, James T Smith, Peter I Croucher, Ryan C Chai, Dylan JM Bergen, Anne K. Lagendijk, Chrissy Hammond, John P Kemp

## Abstract

Zebrafish elasmoid scales are thin, mineralised collagen plates that grow, remodel and regenerate throughout the life-course. However, the cellular and genetic mechanisms underlying these processes, and their potential for modelling human skeletal disease, remain poorly understood. Here, we isolated scales from adult zebrafish and used single-cell RNA sequencing, transgenic reporters, and immunohistochemistry to map diverse and interacting populations of cells. We identified multiple populations of immune, epithelial, neuronal, pigment, and osteoblast cells, and validated their role in the growth phase of skeletal regeneration in vivo. Integration of these data with human genetics and pharmacological information identified cell populations that were enriched for skeletal-disease associated genes that encode targets of approved and experimental compounds. By combining cellular identities, spatial organisation, regeneration-associated gene programmes, and human genetics, we provide a comprehensive cellular reference for understanding the organisation, maintenance, and regeneration of the zebrafish scale as a multicellular skeletal organ. This resource establishes a foundation for investigating conserved skeletal mechanisms and prioritising future functional studies.

## Introduction

Skeletal maintenance, repair, and regeneration depend on the coordinated activity of diverse and interacting cell populations. When dysregulated, skeletal disorders can arise and include osteopetrosis, where too much bone is formed, and osteoporosis, where the skeleton becomes progressively weaker and susceptible to fragility fractures^1,2^. Collectively, these skeletal conditions impose a substantial social and economic burden, and new bone-regulating therapeutics are required^3,4^. However, development of new drugs is hindered by a lack of models in which the effects of compounds on diverse and interacting cell types can be screened at scale.

Zebrafish elasmoid scales (referred to as “scales” in this study) serve as an accessible, living skeletal organ for studying interactions among diverse cell populations and their role in skeletal health. They consist of thin, mineralised collagen plates which grow and are remodelled throughout the life-course^5^. Although they differ from human bone in ultra structure and material composition, scales are formed and remodelled by cells that are similar to mammalian osteoblasts (bone-forming cells) and osteoclasts (bone-resorbing cells) within a rich skeletal environment. Scales are also highly accessible, translucent, and genetically tractable and are well suited to real-time in vivo and ex vivo monitoring of cell and gene activity in response to mechanical load, injury and pharmacological compounds that influence mammalian bone^6–8^. Importantly, due to their inherent capacity for regeneration, scales enable targeted analyses of tissue formation, growth and remodelling. Following removal of a scale, regeneration initiates rapidly and proceeds through a highly co-ordinated sequence of inflammation, tissue formation, mineralisation and remodelling^9,10^. A new scale forms within days and is mineralised and remodelled to match the original size and shape within 2-3 weeks.

Bulk transcriptomic analysis shows that scale regeneration is regulated by hundreds of evolutionarily conserved genes that are also involved in rare and common human skeletal disorders^11^. However, the cells in which these genes function to regulate growth, maintenance, and regeneration remain largely unknown. To address this, we isolated scales from one-year-old zebrafish and performed single-cell RNA sequencing (scRNA-seq) to map diverse cell populations, along with the programmes of genes that define their functions. We validated these predictions by mapping the spatial distribution of different cell types across the scale using transgenic reporters and immunohistochemistry. We then integrated these data with human gene-mapping studies to identify disease-relevant cell populations based on enrichment for rare and common skeletal-disease associated genes. This enabled us to generate an extensive catalogue of genes that are selectively expressed in disease-relevant cells and encode molecules targeted by approved and experimental compounds.

Our study identifies a highly diverse and interacting population of cells, including multiple populations of immune, epithelial, neuronal, pigment and osteoblasts, many of which are enriched for skeletal disease-associated genes. We further predict which populations of cells are enriched for genes upregulated or downregulated during the skeletal growth phases of regeneration; and validated these by observing expansion or reduction in those cell populations *in vivo*. Importantly, we show that many of genes expressed in these disease-relevant cells encode targets of FDA approved compounds and experimental small molecules. Collectively, these new data indicate that scales represent a promising organ in which conserved mechanisms of skeletal biology can be identified and prioritised for future functional studies. To disseminate this new knowledge, we present these data on our dedicated web platform^12^, which is designed to help researchers identify new skeletal disease genes and formulate cellular and mechanistic hypotheses regarding their role in skeletal health. The platform can be accessed at www.musculoskeletal-genomics.org

## Results

### Diverse populations of cells reside within the zebrafish scale

We employed a multiscale approach to map disease-relevant cells and genes within the scale and prioritise them as therapeutic targets for regulating mineralised tissue formation and remodelling (Figure 1a). Our approach started by isolating cells from scales of one-year-old male zebrafish and processing for scRNAseq. Following quality control, a total of 41,794 viable cells were retained. Clustering cells with similar gene expression profiles yielded 26 clusters (Figure 1b). Each cluster corresponded to distinct cell population that differentially expressed a unique combination of genes, which we refer to as a “gene program” (Figure 1c). We then annotated the cell clusters based on expression of canonical marker genes and identified nine clusters of hematopoietic cells and 16 clusters of non-hematopoietic cells (Figure 1d).

**Fig. 1.**
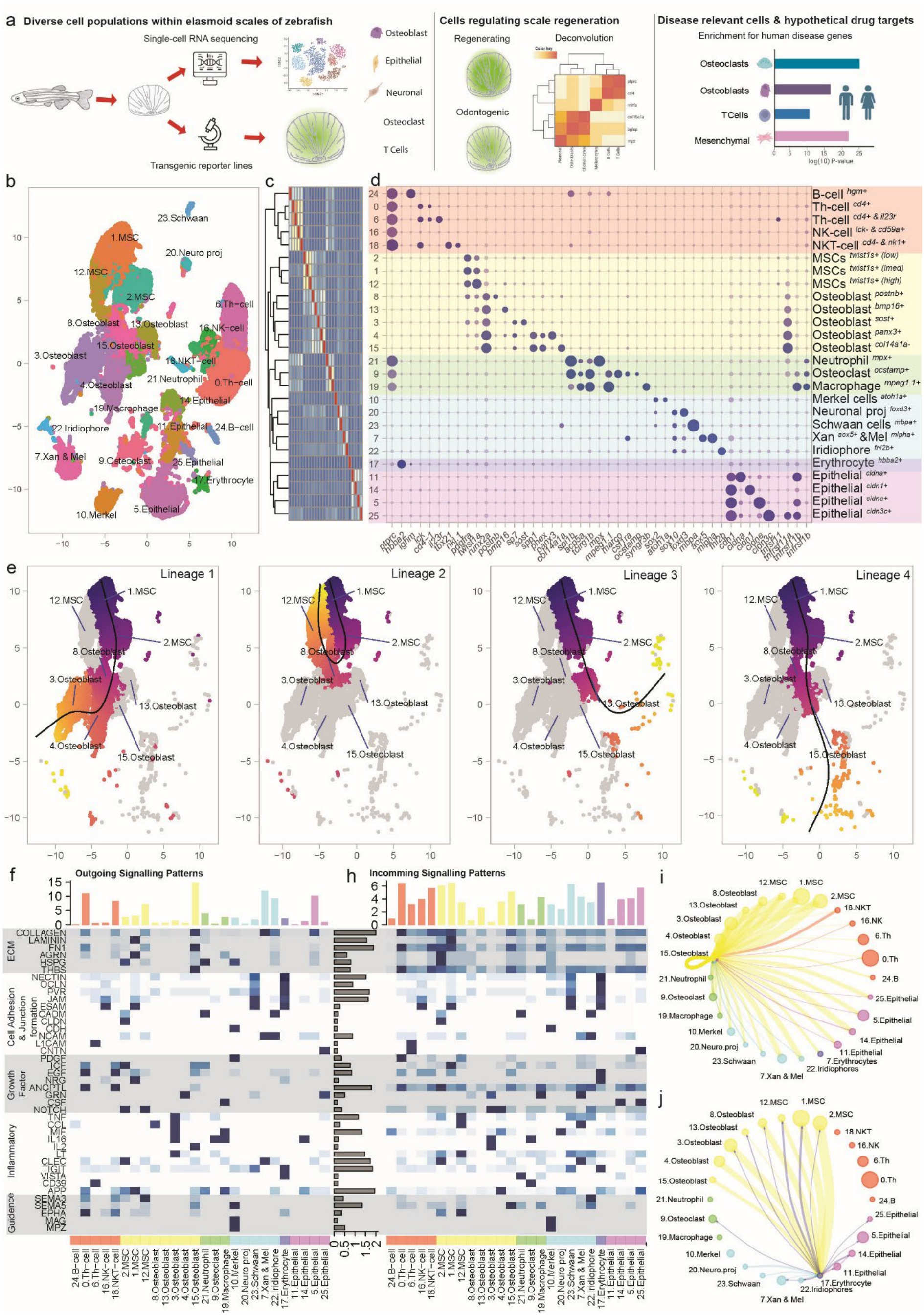
Mapping diverse cell types in zebrafish elasmoid scales. (a) Outline of the workflow used to map disease-relevant cells and genes that regulate mineralised tissue formation and remodelling. (b) UMAP plot derived from scRNA-seq data generated from elasmoid scales of 1 year old male zebrafish showing 26 cell clusters. (c) Dendrogram depicting six broad cell groups, based on cosine similarity of gene programs. (d) Dotplot showing the magnitude of expression and the proportion of cells expressing canonical marker genes across different cell clusters. (e) UMAP plot showing predicted relationship between individual osteoblast lineage clusters determined by pseudo-time trajectory analysis. (f and h) Heatmap depicting of outgoing and incoming signalling roles of different cell clusters based on network centrality analysis. (i and j) Circle plots depicting weighted cell–cell communication networks across all inferred ligand–receptor pairs, showing interactions between osteoblast cluster 15 and all other cell types, and between erythrocytes and all other cell types.

Eight out of nine haematopoietic cell clusters expressed *ptprc,* an established pan-leukocyte marker gene, whereas the remaining cluster expressed *hbba2*, a marker of erythrocytes (Figure 1d). Haematopoietic cells encompassed multiple clusters of lymphoid and myeloid cells. Lymphoid cells were represented by B-cells*^ighm+^* and three clusters of T-cells*^lck+^*, which included two clusters of T-helper cells*^cd4–1+^*, one cluster of Natural killer-like T (NKT) cells *^cd4-& nkl.1+^* and a cluster of Natural-killer (NK) cells*^cd59a+^*. Myeloid clusters*^spi1b+^* were represented by neutrophils*^mpx+^*, macrophages*^mpeg1.1+^* and a heterogenous cluster of osteoclast-like cells that expressed canonical markers associated with both remodelling macrophages (e.g. *mfap4.1*, *mpeg1.1*, *marco, c1qa – c, ccl34a.4*, and *csf1ra*) and osteoclasts (e.g. *acp5a*, *tcirg1b*, *atp6v0d1* & *ocstamp*, Figure 1d).

A look-up of genes involved in the RANKL pathway, which controls osteoclastogenesis^13^, showed that orthologs of RANK receptor (*tnfrsf11a*), and its corresponding decoy receptor OPG (*tnfrsf11b*) were expressed in osteoblast and osteoclast-like cells respectively (Figure 1d). This pattern of expression is opposite to what is observed in mammals and may reflect an error in the reference genome annotation resulting from high sequence homology between the RANK receptor and its corresponding decoy receptor.

Osteoblast lineage cells included 3 clusters of mesenchymal stem cells *^pdgfra+^* (MSCs), two clusters of pre-osteoblasts*^runx2a+ & sp7-^* and three clusters of committed osteoblasts *^runx2a+ & sp7+^.* MSC clusters differed in respect to *twist1a* expression (i.e. low, medium and high expression). *Twist1a* encodes and an anti-osteogenic factor that represses *Runx2* expression and prevents mesenchymal stem cells from differentiating into osteoblasts^14^. Likewise, pre-osteoblasts and osteoblasts could be differentiated based on expression of key osteogenic genes: i.e. pre-osteoblasts*^postnb+^*, pre-osteoblasts*^bmp16+^*, osteoblasts*^sost+^*, osteoblasts*^panx3+^* and osteoblast*^col14a1a+^* (Figure 1d).

Trajectory analyses of osteoblast lineage cells yielded a continuum in which MSCs*^twist1a+ medium^* progressed through MSCs*^twist1a+ low^* to pre-osteoblasts*^postnb+^*, which subsequently branched into four different osteoblast lineages (Figure 1e). The first lineage predicted that pre-osteoblasts*^postnb+^* transitioned through osteoblasts*^panx3+^* and terminated in osteoblasts*^sost+^*. In the second lineage, pre-osteoblasts*^postnb+^* de-differentiated and transitioned to MSCs*^twist1a+(high)^.* Lineages 3 and 4 predicted that pre-osteoblasts*^postnb+^* progressed to either pre-osteoblasts*^bmp16+^* or osteoblasts*^col14a1a+^* respectively.

The remaining non-haematopoietic cells included multiple clusters of neuronal-like cells*^sox2+^*, chromatophores*^pax7a+^* and epithelial cells*^cdh1+^* (Figure 1d). Neuronal-like cells included a cluster of neural crest progenitors*^foxd3+^*, myelinated Schwann cells*^mpz+^* and Merkel cells*^atoh1a+^*. Chromatophores were represented by a cluster of iridiophores *^fhl2b+^* and a cluster of cells expressing a mixture of melanophore*^mlpha+ &^ ^mitfa+^* and xanthophore*^aox5+^* marker genes. Four epithelial cell clusters were also present and included basal epithelial *cells^cldn1+^*, intermediate epithelial cells*^cldna+^*, superficial epidermal cells*^cldne+^* and a cluster of sensory epithelial cells*^cldn3c+^*.

Finally, gene ontology (GO)^15^ enrichment analyses of biological process terms supported several cell annotations. For example, erythrocytes were enriched for “erythrocyte differentiation”, macrophages “autophagy”, chromatophores “pigmentation”, osteoblast*^panx3+^* “ossification” and osteoclast-like cells “proton transmembrane transport” and “lysosomal transport and late endosome to vacuole transport”. However, for other clusters, GO enrichment was dominated by terms that were less definitive and may reflect challenges in mapping orthologous genes and pathways across species.

### Cellular communication is widespread within the zebrafish scale

To predict how cell populations interacted with one another in the scale, we performed cell–cell communication analyses. Expression of ligand–receptor pairs within and between different clusters implicated 42 pathways, which we categorised into two structural groups and four signalling groups. (Figure 1f and h). Structural groups encompassed pathways involved in extracellular matrix organisation (COLLAGEN, LAMININ, FN1, AGRN, HSPG, THBS) and cell to cell adhesion and junction formation (NECTIN, OCLN, PVR, JAM, ESAM, CADM, CLDN, CDH, NCAM, L1CAM, CNTN). The four signalling groups included growth factor signalling (PDGF, IGF, EGF, NRG, ANGPTL, MK, GRN, CSF, NOTCH), inflammatory signalling (TNF, CCL, MIF, IL16, IL2, LT, CLEC, TIGIT, VISTA, CD39), and guidance signalling (APP, MIF, MK, SEMA3, SEMA5, EPHA MAG, MPZ).

Network centrality analysis of the inferred cell–cell communication network identified osteoblasts*^col14a1a+^* as dominant signallers, with the highest overall outgoing communication probability of all cell populations (Figure 1f). Signalling was attributable to expression of ligands mediating multiple extracellular matrix organization pathways (e.g. COLLAGEN, FN1, and THBS), one growth factor signalling pathway [i.e. midkine pathway (MK), which inhibits bone formation in response to mechanical loading^16^], and one inflammatory signalling pathway [i.e. interleukin-2 (IL2), which may indirectly regulate bone remodelling via T and NK cells]. Since receptors for one or more of these ligands were expressed in every other cell cluster, we predict that osteoblasts*^col14a1a+^* act as a central regulator of scale homeostasis, coordinating the functions of diverse cell populations (Figure 1i). This contrasted with other osteoblast populations, which expressed ligands mediating growth factor signalling and inflammatory signalling respectively. For example, the cluster of osteoblasts*^panx3+^* primarily expressed ligands mediating the progranulin signalling pathway (GRN), which promotes bone formation and regeneration and prevents bone resorption by osteoclasts^17,18^ (Figure 1f). Osteoblasts*^sost+^,* on the other hand, expressed ligands targeting TNF, CCL, MIF, IL-16, and LT, some of which regulate the recruitment of monocytes and their differentiation into osteoclasts^19^.

Erythrocytes, had the highest overall incoming communication probability across all cell populations and were identified as dominant receivers, followed by MSC *^twist1a+ (low)^* and MSC *^twist1a+ (med)^*, T-helper*^cd4+^* and Schwaan*^mbpa+^* cell clusters (Figure 1h). Unlike their mammalian counterparts, erythrocytes of fish retain their nucleus and are transcriptionally active^20^. Erythrocytes expressed receptors of ligands that were mainly expressed by osteoblast lineage cell clusters and mediated pathways linked to cell - cell adhesion and junction formation, growth factor signalling and inflammatory signalling (Figure 1j). MSC *^twist1a+ (low)^* and MSC *^twist1a+ (med)^* expressed receptors that mediate a mixture of share and unique pathways involved in extracellular-matrix organization, growth factor signalling, and inflammatory signalling. This contrasted with MSC*^twist1a+(high)^*, which mainly expressed receptors that mediated inflammatory pathways: TNF, CCL and LT (Figure 1h).

Collectively these results show that cells within the scale exhibit extensive communication and this exemplified by osteoblasts which are predicted to regulate scale homeostasis by expressing ligands of pathways linked to bone formation and remodelling.

### Cellular diversity varies across different anatomical regions in the scale

To validate predicted cell populations from single-cell analyses, we employed transgenic reporters and immunohistochemistry to visualise different cells and their spatial arrangement relative to key landmarks in the zebrafish scale. Anatomically, elasmoid scales have two surfaces: an external (episquamal) surface and an internal (hyposquamal) surface^21^ (Figure 2a). The episquamal surface faces outward toward the environment and is in direct contact with the overlying epidermis (Figure 2b). This surface comprises a thin, highly mineralized layer containing a central growth focus, concentric calcified ridges (circuli) formed during periodic growth cycles, radial unmineralized grooves (radii) that provide structural flexibility, and a growth margin along the posterior edge of the scale. In contrast, the hyposquamal surface is located deep within the dermal pocket and consists of a thick, incompletely mineralised layer of interwoven collagen fibrils, which can be visualized using the Col10a1a fusion protein reporter (Figure 2c).

**Fig. 2.**
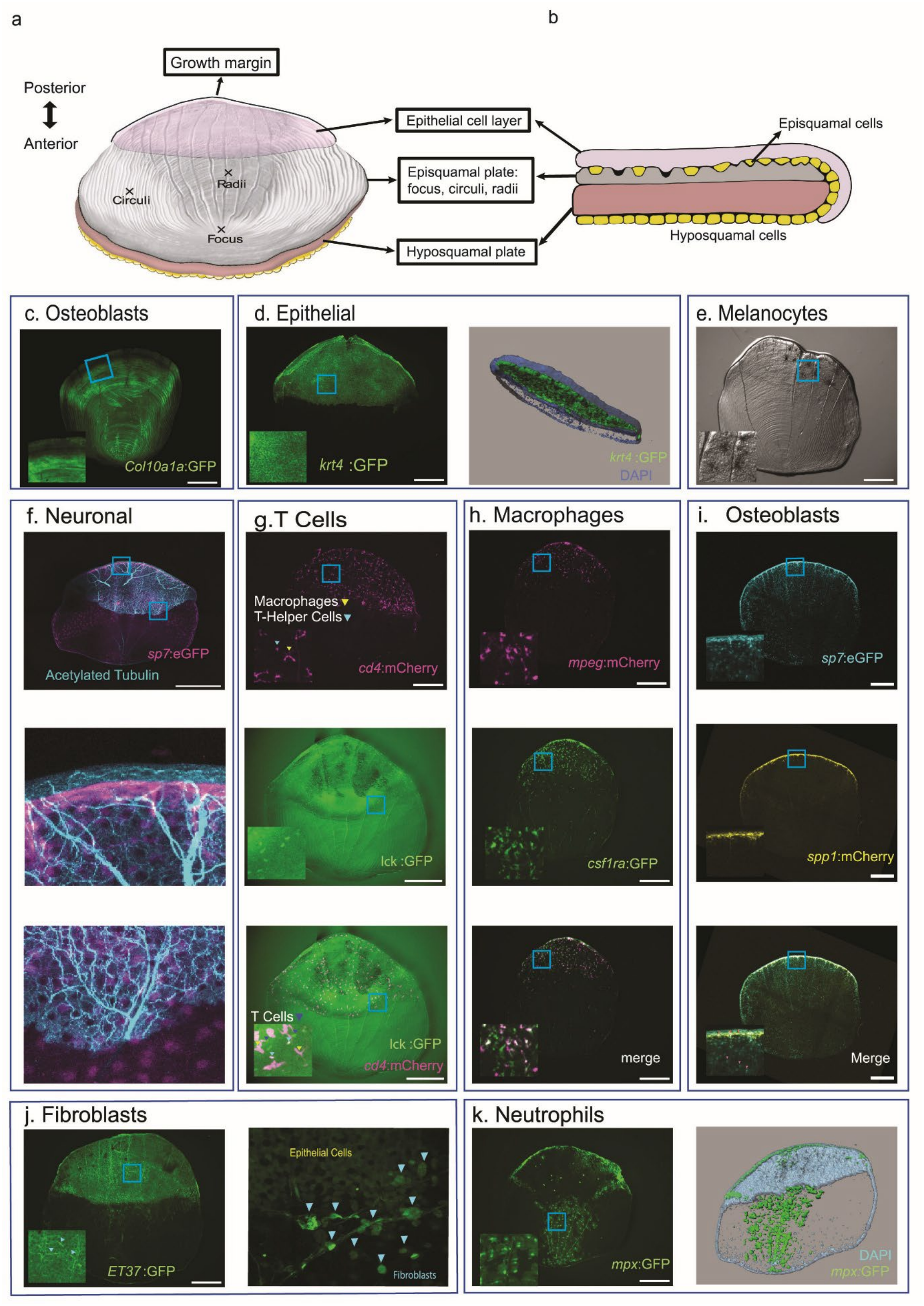
Spatial localisation of different cells on the ontogenetic zebrafish scale. (a) Schematic representation of a zebrafish scale illustrating the hyposquamal plate (dark pink), the episquamal plate (grey) featuring the focus, radii and circuli (indicated by x), the epithelial cell layer (light pink), and the posterior growth margin. (b) Schematic of longitudinal section through the scale in (a), showing location of episquamal cells and hyposquamal cells. (c) Whole-mount image Col10a1a:GFP expression in the scale (d) Wholemount image and corresponding 3D reconstruction of krt4:GFP labelled epithelial cells (green), with DAPI-stained nuclei (blue) shown in the reconstruction. (e) Melanocytes (black) distributed across the scale surface (f) Whole-mount image of Acetylated Tubulin (cyan), labelling neuronal axons, and osterix (magenta), labelling osteoblasts (g) Whole-mount images of cd4:mCherry (magenta) labelling macrophages and T helper cells, and lck:GFP (green) labelling T cells. Insets highlight macrophages (yellow arrowhead), T helper cells (light blue arrowhead) and non-helper T cells (dark blue arrowhead). (h) Whole-mount images of mpeg:mCherry (magenta) and cfms:GFP (green) labelling macrophages, with the corresponding merged image. (i) Whole-mount images of osx:eGFP (cyan) and spp1:mCherry (yellow) expression, with the corresponding merged image and inset of the posterior scale margin. Red arrowheads indicate double-positive (osx⁺/spp1⁺) cells, and pink arrows indicate osx⁺ single-positive cells. (j) Whole-mount image of ET37:GFP expression (green), marking fibroblasts (light blue arrowheads) on the hyposquamal surface against background epithelial expression. (k) mpx:GFP-labelled neutrophils (green) and corresponding 3D reconstruction with DAPI (blue).

The posterior region of the episquamal surface was covered by a layer of epithelial*^krt4:GFP+^* cells (Figure 2d). Within this epithelium, black stellate melanophores were interspersed among organized bundles of neuronal axons (Figure 2e), which were labelled by acetylated tubulin. Axon bundles appeared to extend from the epithelium to within the growth margin and scale radii (Figure 2f). T-cells*^lck:GFP+^*, T-helper cells*^cd4–1:mCherry+^* and two macrophage population (differentiated by expression of *csf1r* and *mpeg1.1* marker genes) were also observed in the epithelial layer near neuronal axons (Figure 2g and 2h). Few of these cells were present within scale radii.

Osteoblasts*^sp7:GFP+^* were located on the posterior edge and distributed throughout the scale, and osteoblast*^spp1:mCherry+^* were largely restricted to the growth margin (Figure 2i). Osteoblasts were also found in the radii along with a population of elongated fibroblasts that were visualised using the zebrafish enhancer trap line Et(krt4:EGFP)sqet37 (Figure 2j). In contrast to other cell types, the location of neutrophils*^mpx:GFP+^* was more varied between scales. They were largely present in the anterior and posterior edges of the episquamal surface as well as within central regions – occupying the central circuli and radii. Few neutrophils were observed on the lateral sides (Figure 2k).

Cell populations were distributed more uniformly on the hyposquamal side of the scale, and they mainly consisted of osteoblasts*^sp7:GFP+^* and rounded fibroblasts*^ET37:GFP+^*. One noticeable difference was that axon bundles appeared thicker than on the episquamal side (Figure 2f).

In summary, cell populations differed between plate surfaces and anatomical sites. The radii exhibited the highest cell diversity, encompassing immune, neuronal, osteoblast, and fibroblasts. This was followed by the growth margin, where osteoblasts and neuronal cells predominated. The epithelium consisted of epithelial, immune, and neuronal cells), whereas neutrophils were present in the circulli.

### Osteoblast, osteoclast and neuronal lineage cells are more transcriptionally active during scale regeneration

To predict which cell-populations regulate the formation, mineralisation and remodelling of new scale tissue, we projected bulk-RNA seq data from 9-day post-harvest (dph) regenerating scales^11^ onto our single-cell scale data (Figure 3a, Methods). We used over-representation analyses (ORA) to identify whether gene programs of different cell clusters were enriched for genes that were differentially expressed in regenerating vs odontogenic scales. Gene programs of osteoblast lineage, osteoclast-like, neuronal and iridophores were enriched for genes upregulated during regeneration (Figure 3b). Conversely, gene programs of epithelial cell clusters, macrophages and Merkel cells were enriched for downregulated genes (Figure 3c). Importantly, MSC *^twist1a+ (high)^*, MSC *^twist1a+ (med)^* and osteoclast-like cells, which were enriched for genes upregulated during regeneration, were also enriched for down regulated genes. This suggested a dynamic shift in the regulatory landscape during regeneration, with some biological processes being activated and others suppressed in MSCs and osteoclast-like cells.

**Fig. 3.**
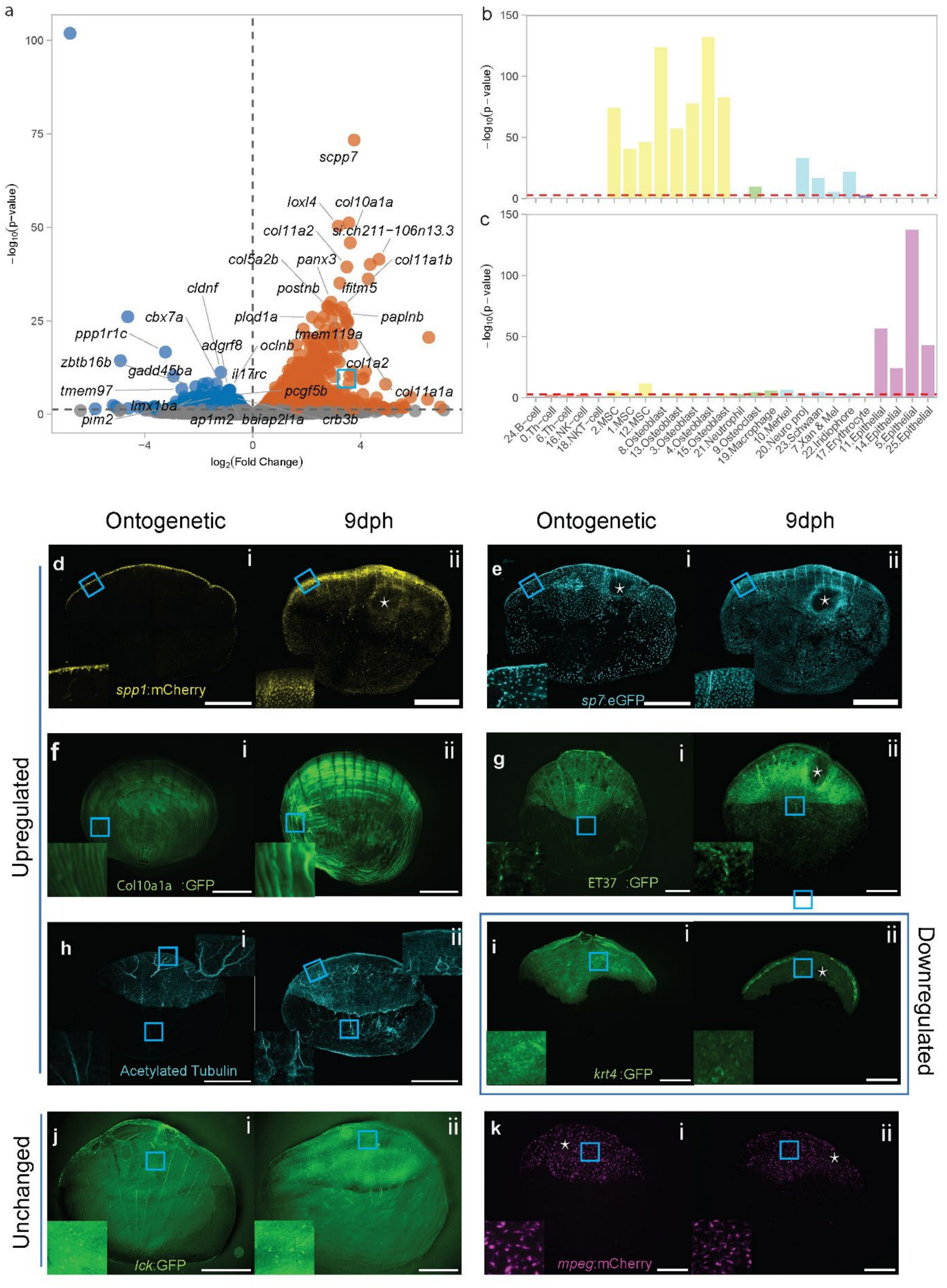
Identifying cell types involved in zebrafish scale regeneration. (a) Volcano plot illustrating differentially expressed genes (DEGs) identified from bulk RNA-seq analysis of odontogenic scales vs 9dph regenerating scales. (b and c) Bar plot illustrating the enrichment of cell clusters for genes that are upregulated and downregulated during scale regeneration. (d–k) Whole-mount fluorescence images of ontogenetic (i) and regenerating (ii) scales at 9 days post-harvest. White asterisks indicate regions damaged by tweezers during harvest. (d) spp1:mCherry, spp1+ osteoblasts (e) sp7:eGFP, sp7+ osteoblasts (f) Col10a1a:GFP, Col10a1a protein (g) ET37:GFP, fibroblasts (h) Acetylated tubulin, neuronal axons. (i) krt4:GFP, krt4+epithelial cells(j) lck:GFP, lck+ T cells. (k) mpeg:mCherry, mpeg1+ macrophages.

To validate these predictions, we used transgenic reporters and immunohistochemistry to describe differences in cell abundance, activity and spatial location in regenerating and odontogenic scales. Osteoblast lineage cells showed pronounced increases in marker gene expression and cell abundance at 9dph. *Spp1+* osteoblasts localised to a thicker posterior band and were more widely distributed (Figure 3d), and s*p7+* osteoblasts covered the entire regenerating scale with higher density (Figure 3e). Consistent with these observations, *col10a1a*:GFP expression increased markedly (Figure 3f). Fibroblasts*^et37:GFP^* dramatically increased in number, particularly in the hyposquamal layer, where cells were more rounded (Figure 3g). Elongated fibroblasts observed in scale radii in ontogenetic scales were no longer visible. Neuronal axons were also denser at the posterior margin and new axons, which were not apparent in the odontogenic scales, appeared in the proximal half of the scale (Figure 3h).

Epithelial cells*^krt4:GFP^* maintained their overall distribution, however brighter cells appeared along the distal blastemal edge (Figure 3i). Similarly, macrophage populations expressing *mpeg* or *csf1r*, T-cells*^lck:GFP^* and T-helper cells*^cd4:mCherry+^* maintained their epithelial and within radii localisations, although we noted a slight increase in macrophage numbers at 9dph (Figure 3j and k).

Collectively these data show that osteoblast lineage cells, neuronal cells and macrophages exhibit spatial expansion and activation during scale regeneration, while other haematopoietic lineages largely remain unchanged.

### Osteoblast and osteoclast lineage cells are enriched for genes involved in rare human skeletal disorders with abnormal bone mass

We next defined disease-relevant cell populations based on expression of evolutionary conserved genes involved in rare human monogenetic skeletal disorders. The International Skeletal Dysplasia Society (ISDS) nosology of genetic skeletal disorders was used for these analyses. This database encompassed 533 protein-coding genes linked to 719 disorders that had been grouped into 41 broad categories with shared clinical symptoms, radiographic features and molecular abnormalities^22^.

Orthologs of 253 (53%) skeletal disorder genes were differentially expressed in the scale. 155 were expressed across cell lineages, 66 were lineage specific and 32 were cell specific (Figure 4a). ORA showed that osteoblast lineage cells, and osteoclast-like cells were enriched for genes involved in disorders with abnormally low and high bone mass respectively (p.adj < 0.05, Figure 4b). Specifically, osteoblasts*^sost+^*, osteoblasts*^panx3+^*, osteoblasts*^postnb+^* and MScs*^twist1a+(low)^* were enriched for genes involved in osteogenesis imperfecta and related disorders with low bone mass and bone fragility. Osteoblasts*^panx3+^* expressed 16 out of 35 osteogenesis imperfecta genes, which was ∼6.5 times more genes than expected by chance (p.adj = 4×10^−7^). Interestingly, osteoblasts*^postnb+^* were also enriched for genes involved in syndromes featuring craniosynostosis, expressing 9 out of these 27 disorder genes. Macrophages and osteoclast-like cells were enriched for genes involved in osteopetrosis and related osteoclast disorders (Figure 4b). Osteoclasts-like cells expressed 11 out of 16 osteopetrosis genes, which was 8× more genes than expected by chance (p.adj = 4×10^−6^).

**Fig. 4.**
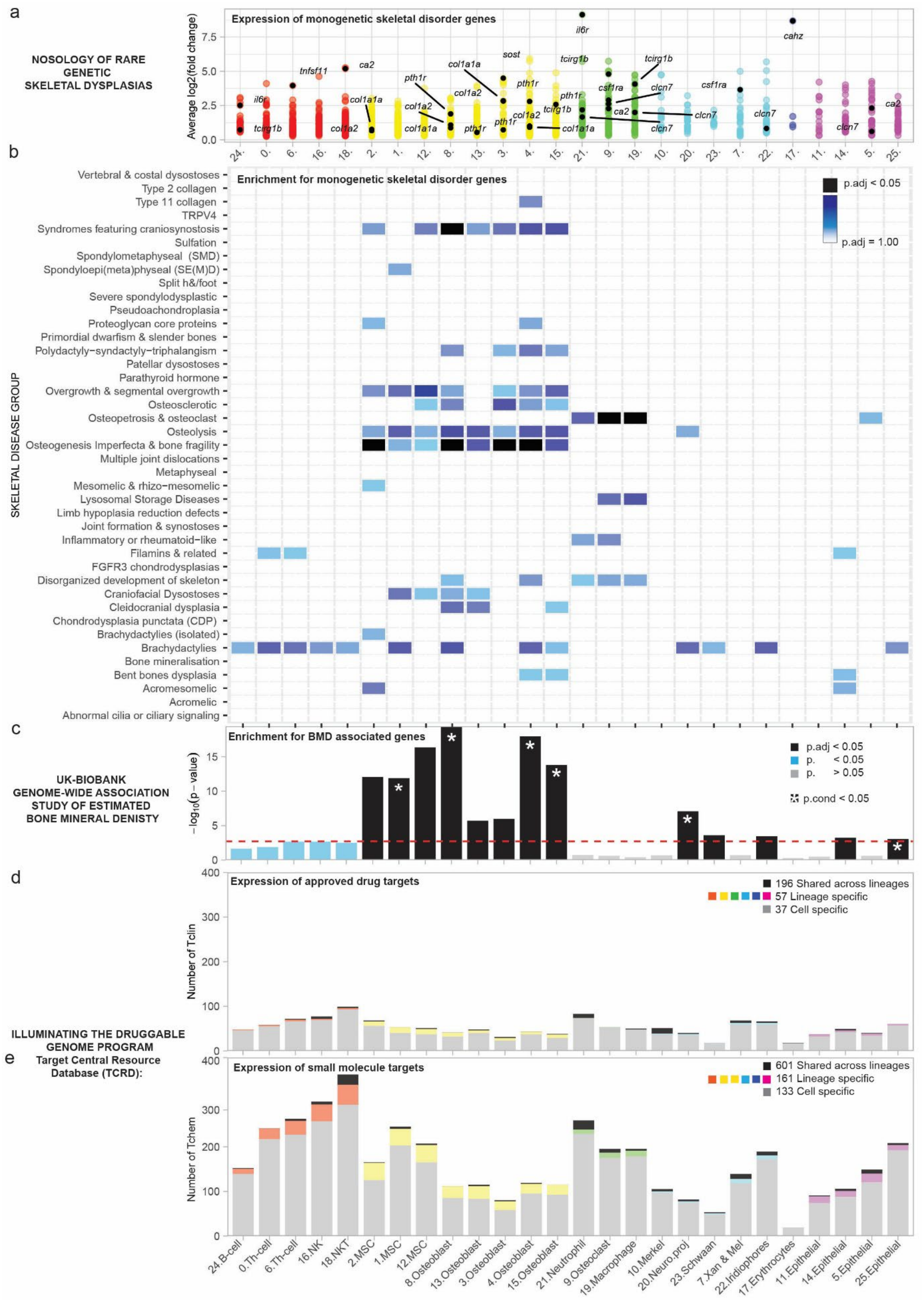
Identifying disease relevant cells based on enrichment for skeletal disease genes. (a) Dot plot illustrating expression of monogenic skeletal disorder gene within different cell clusters. (b) Tile plot illustrating enrichment of cell clusters for genes that cause different groups of monogenetic skeletal disorders. (c) Bar plot illustrating enrichment of cell clusters for genes that are associated with estimated bone mineral density measured in a population-based cohort of adults (d) Stacked bar chart illustrating the number of genes expressed in each cell cluster that encode targets of FDA approved drugs (e) Stacked bar chart illustrating the number of genes expressed in each cell cluster that encode targets of small molecules

Together, these analyses demonstrate that in zebrafish, cells of the osteoblast and osteoclast lineage are likely to be relevant to modelling conserved cellular and genetic mechanisms underlying rare bone mass disorders in humans.

### Osteoblast, neuronal, and sensory epithelial cells are enriched for genes associated with bone mass variation in human populations

Rare and common disorders often share overlapping genetic architecture, where rare pathogenic mutations and common genetic variants perturb the same molecular pathways^23^. We performed MAGMA gene set analyses (GSA) ^24^ to investigate whether cell clusters enriched for genes involved in rare skeletal disorders with abnormal bone mass were also enriched for common genetic variation associated with inter-individual differences in estimated bone mineral density (eBMD), which is a predictor of age-related osteoporosis and fragility fractures^12^.

Osteoblast lineage cell clusters were enriched for genes associated with eBMD, as were neuronal cells, iridiophores and two clusters of epithelial cells (Figure 4c). As many genes are common to these non-hematopoietic cell clusters, we performed pairwise conditional GSA^25^ to determine whether enrichment was explained by shared or unique genes. Six out of eight osteoblast lineage cells remained enriched for eBMD associated genes and these included osteoblasts*^panx3+^*, osteoblasts*^col14a1a+^*, preosteoblasts*^postnb+^*, MScs*^twist1a+(med)^* and MScs*^twist1a+(high)^*. (p_conditional_ < 0.05, Figure 4c). Neuronal progenitors and sensory epithelial cells*^cldn3c+^* were also enriched after accounting for shared genes. Finally, we performed post-hoc permutation analysis to ensure enrichment was attributable to most of the gene expressed in these cells^25^. Between 74 and 98% of genes contributed to enrichment suggesting enrichment was not unduly influenced by a small subset of eBMD associated genes.

Together, these analyses demonstrate that osteoblasts, neuronal progenitors and sensory epithelial cells*^cldn3c+^*may be relevant to modelling conserved cellular and genetic mechanisms regulating common human skeletal disease traits.

**Fig. 5.**
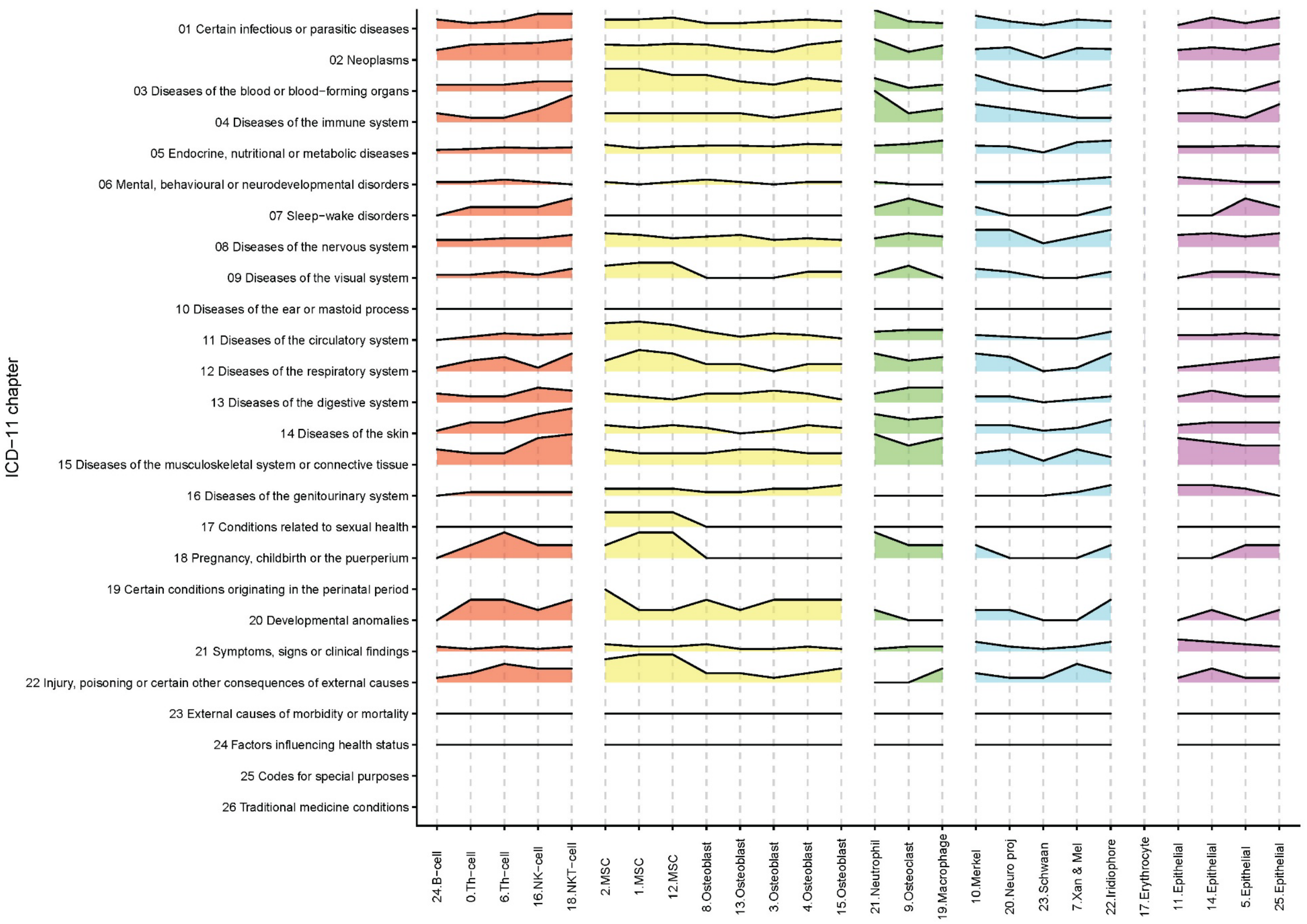
Identifying cells that express drug targets linked to ICD11 chapter codes. (a) Ridge plots illustrating the proportion of FDA approved drug targets for a particular IDC11 chapter code that are expressed in each zebrafish cell.

### Approved drug targets for a wide range of indications are expressed in zebrafish scales

To determine whether genes encoding targets FDA approved drugs are expressed within the scale, we intersected the gene-expression programs of all cell clusters with data from the Therapeutic Target Database^26^. The database included human genes encoding approved targets, each target’s corresponding indication, and each indication’s corresponding chapter code in the World Health Organization’s International Classification of Diseases, 11th Revision (ICD-11).

Neutrophils expressed the largest proportion of targets linked to a particular ICD11 code, expressing 7 out of 23 (30%) targets of drugs approved for treating diseases of the immune system (ICD code 04). A focused lookup of targets linked to ICD15 (Diseases of the musculoskeletal system or connective tissue) showed that osteoblast lineage cells expressed the gene encoding RANKL which is targeted by denosumab and reduces bone resorption by blocking osteoclast differentiation^27^. Osteoblasts also expressed genes encoding PTH1R and SOST, which are targeted by teriparatide and abaloparatide, and romosozumab, respectively to stimulate bone formation by osteoblasts^28^. Multiple cell types, including macrophages and three epithelial cell clusters expressed the gene encoding FDPS, which is the target of bisphosphonates, which disrupt the mevalonate pathway and result in osteoclast death.^29^

To determine whether gene programs of cell clusters were enriched for targets linked to a particular ICD11 chapter code, we performed ORA. Little evidence of enrichment was observed for all clusters, apart from osteoblasts*^col14a1a+^*, which expressed 21 of 114 targets approved for treating abnormal or uncontrolled cellular proliferation (p.adj < 0.05). A closer examination of the data showed that multiple cell clusters from different cell lineages expressed targets linked to the same ICD-11 code, a finding that may explain the overall lack of enrichment due to ICD11 codes encompass a range of indications with differing pathophysiology.

These analyses reveal that many approved drug targets are differentially expressed in the scale, and these include FDA approved targets of osteoanabolic and antiresorptive therapies.

### Genes encoding hypothetical targets for drug repurposing and drug discovery are expressed in zebrafish scales

Retrospective analyses of drug development pipelines indicate that therapeutic targets expressed in specialised tissues are less likely to cause adverse side effects when compared with targets that are more widely expressed^30^. Likewise, targets that are genetically associated with human disease traits have higher clinical trial success rates compared to those without genetic support^31^. Thus, to identify hypothetical opportunities for drug repositioning and discovery, we integrated gene expression and genetic association data with information from the Illuminating the Druggable Genome Program (IDP) ^32^. The IDP included 704 proteins with established mechanisms of action that are targeted by FDA approved therapeutics (denoted “Tclin”), and 1,903 proteins known to bind small molecules with high potency without necessarily being targets of approved drugs (“Tchem”).

Genes encoding 290 (33%) approved targets and 895 (47%) small molecule targets were expressed in the scale. Most were expressed across different cell lineages [196 (68%) approved and 601 (67%) small molecules], while fewer were lineage-specific [57 (20%) and 161 (18%)] and the least were cell specific [37 (13%) and 133 (15%), Figure 4d and 4e]. Re-analysis of targets that were robustly associated with eBMD identified 34 approved targets expressed in osteoblast lineage cells. Twenty-nine (85%) were expressed across multiple cell lineages, whereas 4 (12%), were restricted to one or more osteoblasts lineage cells (i.e. PTH1R, CALCRL, TEK and CACNA1G) and one was cell specific (i.e. SOST, Figure 6a and 6b). These analyses highlighted existing osteoanabolic drug targets (SOST and PTH1R), and 3 hypothetical opportunities for drug repurposing, of which *CALCRL* has direct links to skeletal health, and TEK and CACNA1 have indirect links.

**Fig. 6.**
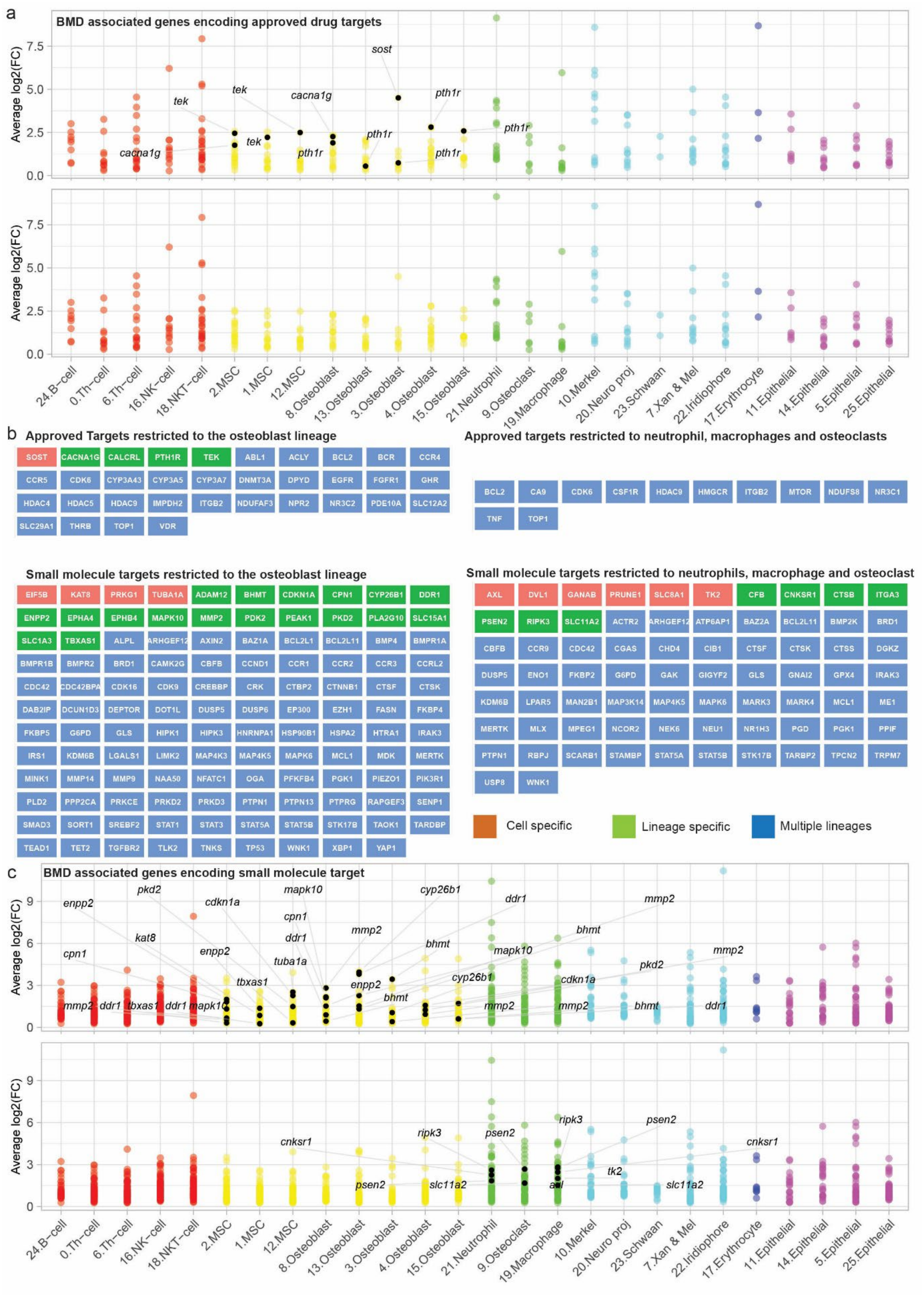
Identifying genes expressed in zebrafish scale cells that are associated with BMD and targeted by approve or experimental compounds. (a) Dot plot of showing expression of BMD-associated genes that encode approved drug targets. (b) Tile plot describing symbols of BMD-associated genes that encode approved drug targets or targets of small molecules that are also restricted in expression to the osteoblast lineage or to the group containing neutrophils, macrophages and osteoclast-like cells. (c) Dot plot of showing expression of BMD-associated genes that encode targets of small molecules.

Our analyses further identified 12 FDA approved drug targets that were associated with eBMD and all of them were restricted to the lineage of neutrophils, macrophages and osteoclast-like cells. These included 8 targets with direct roles in bone homeostasis (i.e. CSF1R, NR3C1, TNF, ITGB2, HDAC9, MTOR, CDK6, and BCL2), 2 with indirect roles (HMGCR and CDK6) and 2 seemingly unrelated to bone (NDUFS8, TOP1, Figure 6a and b).

When repeating the analysis for genes encoding targets of small molecules (Tchem), 199 targets were expressed in osteoblasts. Ninety-seven (82%) were expressed across multiple lineages, 18 (15%) were lineage specific and 4 were cell specific (Figure 6b and 6c). Of the 22 lineage and cell specific targets, 11 have direct roles in bone biology, 4 have emerging roles and the remaining 6 were linked to generic housekeeping cellular mechanisms. In osteoclast-like cells, 72 targets were expressed, of which 59 were expressed in multiple cell lineages, 7 were lineage specific and 6 were cell specific (Figure 6b and 6c). Of the 13 lineage and cell-specific targets, 5 have direct roles in bone biology, 4 have emerging or indirect links and 4 have no established bone-specific functions.

Collectively these analyses reveal that osteoblasts and osteoclast-like cells express many lineage-restricted targets that are associated with skeletal disease and are targeted by approved and experimental compounds.

## Discussion

Bone growth, remodelling and repair are essential for maintaining skeletal health, yet the cellular and genetic mechanisms that govern them remain incompletely understood. Research is hindered by a scarcity of models that are physiologically relevant, scalable and in which the interactions of different cell populations can be assayed, which are necessary for mechanistic studies and drug development^33^. In this study, we evaluated the potential of zebrafish elasmoid scales for studying mechanisms regulating growth, remodelling and regeneration of mineralised tissues. We show that scales are a readily obtainable, imageable and genetically tractable skeletal organ that recapitulates several cellular and genetic regulatory mechanisms that are evolutionary conserved, relevant to skeletal health and amenable to pharmacotherapeutic intervention.

ScRNAseq revealed a diverse repertoire of cell types in adult-derived scales, including multiple immune and non-haematopoietic populations that interact via complex signalling pathways. These included bone resorbing osteoclast-like cells, and multiple populations of osteoblasts, which were predicted to have distinct roles, ranging from actively secreting and mineralising matrix, to coordinating a many other cells, including osteoclasts via structural, growth factor and immune signalling pathways. Deconvolution of bulk transcriptomic data from regenerating scales predicted the coordinated activation of osteoblasts, macrophages and osteoclast-like cells during new tissue formation and remodelling, whereas other cells showed less pronounced changes. Trajectory analysis further supported differentiation states linking these populations; suggesting that they represent progressive stages of osteoblast maturation rather than a single homogenous scale-forming cell type. The spatial organisation of osteogenic populations is consistent with previous evidence that scale growth involves coordinated cellular behaviours. Aman et al. (2023) demonstrated the progressive displacement of scale-forming cells during growth^21,34^, while De Simone et al. (2021) showed that travelling waves of ERK activity coordinate osteoblast growth across regenerating scales^9^. Together, these studies highlight the importance of spatial and temporal organisation in scale growth and regeneration, providing a context for interpreting the distinct osteogenic populations and their distributions identified here.

Similarly, our data support the existence of a peripheral osteogenic growth zone, with multiple osteoblast states which expand during regeneration in an ordered sequence The distinct distributions of immune, epithelial and neural populations further demonstrate that scales contain a complex cellular environment extending beyond the cells directly responsible for matrix deposition and resorption. Mapping regeneration-associated transcriptional programmes onto the scale atlas identified osteogenic, immune and neuronal populations associated with regeneration at 9 days post-harvest. Spatial analyses supported these findings, revealing broader posterior *spp1* expression, increased *sp7* and *col10a1a* expression across regenerating scales which show spatial concordance with changes to collagen organisation and mineralisation, and increased neural staining towards the distal scale edge^5^. Together, these observations suggest that regeneration involves coordinated changes across multiple skeletal and non-skeletal populations rather than simply increased activity of a homogeneous osteoblast population. Predicted ligand–receptor interactions further identify potential signalling relationships through which these populations may coordinate tissue formation and remodelling, although functional validation will be required to establish their roles.

Enrichment for genes linked to skeletal disease further supported the translational value of the scale model by showing that cellular and genetic pathways governing bone mass in osteoblast and osteoclast-like cells are to some extent shared, and that perturbations in these pathways may recapitulate rare and common bone mass traits. Integrating these data with pharmacological evidence further highlighted many lineage-restricted targets within osteoblasts and osteoclast-like cells that were robustly associated with bone mass in human populations. These included approved osteoanabolic and anti-resorptive drug targets, in addition to multiple targets of approved and experimental drugs that warrant further investigation.

Despite these strengths, several important caveats need to be considered. Zebrafish scales differ from mammalian bone in origin, structure and loading, all of which can affect cell behaviours, despite the similarity of the cell types and the genetic control of these cells. Second the genome of zebrafish is duplicated, and this presents challenges when mapping orthologous genes, especially when paralogs evolve distinct regulatory roles but map to one human gene. In addition, inferred ligand–receptor interactions represent predictions based on gene expression rather than direct evidence of functional signalling, while changes in deconvolved population signatures cannot unambiguously distinguish altered cell abundance from transcriptional changes within populations. Finally, expression-based target prioritization does not capture post-translational regulation, cross species target conservation, drug-target engagement, or pharmacokinetic constraints that ultimately determine drug efficacy and safety.

In conclusion, our study establishes a cellular reference for understanding the organisation, maintenance, and regeneration of the zebrafish scale as multicellular skeletal organ. By integrating cellular identities, spatial organisation, regeneration-associated programmes, and human skeletal disease genetics, this resource provides a foundation for investigating conserved skeletal mechanisms and prioritising future functional studies.

## Methods

### Zebrafish scale extraction and dissociation for single cell RNA sequencing

Animal experiments for the single cell experiments, were approved by The University of Queensland’s Molecular Biosciences Animal Ethics Committee. Project number 2022/AE000675, while reporter imaging scale harvesting and regeneration experiments were performed at the University of Bristol, ethics were approved by the Bristol Animal Welfare and Ethical Review Body (AWERB) and performed under UK Home Office Project Licence. One year old, wild type (WT), male zebrafish (N=15) were sacrificed via ice bath. Zebrafish were transferred to a petri dish lid under dissection scope, and a pair of forceps was used to remove individual scales. A tine was run along short sections of scales, posteriorly to anteriorly and scales were removed across two to three rows of scales at a time. Scales were then transferred to a 2ml Eppendorf tube containing phosphate buffered saline (PBS, without Calcium or Magnesium). Several washes were performed with PBS to remove debris and mucous from the scale surface.

PBS was removed post wash and replaced with a dissociation matrix (DM). A Liberase Thermolysin Medium (TM) DM was used, consisting of 480μl Hank’s Balanced Salt Solution (HBSS, without Calcium or Magnesium) and 20μl 2.5mg/ml Liberase per 500μl. Tubes were incubated at 30°C for seven minutes and agitated once every minute. DM was then removed and transferred to new Eppendorf tubes (split between multiple tubes if necessary) and an appropriate volume of Dulbecco’s Modified Eagle Medium (DMEM, GIBCO, Invitrogen) with bovine serum albumin (BSA) was added (for every 500μl of DM, 800μl of DMEM with BSA was added). Tubes were then centrifuged for 5 minutes at 700x g. Dissociation was repeated three times, after which pellets were resuspended in 500-1000μl of DMEM with BSA. Cells were filtered through a 70μm nylon mesh into a 50ml falcon tube, and the filter was washed with DMEM with BSA. Filtered cells were then transferred to 2ml falcon tubes and centrifuged for five minutes at 700x g. Supernatant was removed, pellets resuspended, and cells pooled into a single tube for sequencing.

### Single-cell RNA sequencing

Library preparation was performed at the Institute for Molecular Bioscience Sequencing Facility (The University of Queensland). Single cell suspensions were partitioned into 4 batches and barcoded using the 10X Genomics Chromium Controller (10X Genomics) and the Single Cell 3’ Library and Gel Bead Kit (V3.1; 10X Genomics; PN-1000121). Cells from each batch were loaded onto the Chromium Single Cell Chip G (10X Genomics; PN-1000120) to target 10,000 cells. The 10X Genomics Chromium User Guide was followed for ‘gel beads-in-emulsion’ generation and barcoding, cDNA amplification, and library construction. Libraries were quantified on the Agilent BioAnalyzer 2100 using the High Sensitivity DNA Kit (Agilent, 5067-4626).

Sequencing was performed at Microba, based at the Translational Research Institute in Brisbane. Denatured libraries were loaded onto an Illumina NovaSeq6000 and sequenced using an SP 100 cycle flow cell as follows: 28bp (Read1), 10bp (i7 index), 10bp (i5 index), 90bp (Read2).

#### Pre-processing of 10x scRNA-seq data

Raw sequencing data was processed using the CellRanger pipeline (version 7.1.0, 10x Genomics) and the zebrafish reference genome (GRCz11) ^35^. Count matrices were loaded into R (version 4.4.2) and processed using the Seurat R package (version 5.3.1) ^36^. Gene Ensembl IDs were used as gene identifiers in the count matrices.

For each batch, we first filtered for genes detected in at least 3 cells and cells with at least 200 detected genes. Cell QC metrics were computed and visualised using violin plots in R and batches were deemed to be similar (i.e., no detectable batch effects). Mitochondrial QC metrics were calculated with the PercentageFeatureSet() function in Seurat. Subsequently, based on visual inspection of QC plots, we removed cells with fewer than 500 or more than 2500 distinct genes detected, or cells with more than 10% of unique molecular identifiers stemming from mitochondrial genes.

The four count matrices were then merged to form a single consolidated count matrix using the JoinLayers() function in Seurat. Finally, we used the scDblFinder R package (version 1.20.2) to identify and remove heterotypic doublets ^37^. The final count matrix comprised 24,212 genes and 41,794 cells.

#### Dimensionality reduction and clustering of 10x scRNA-seq data

Raw count data was normalised using the default settings of the SCTransform() function in Seurat ^38^. Dimensionality reduction of the normalised gene expression data was performed using principal components analysis (PCA). Based on visual inspection of the PC variance plot, the first 30 PCs were selected for further non-linear dimensionality reduction using the uniform manifold approximation and projection (UMAP) ^39^ method, and for computation of the shared nearest neighbours graph using the FindNeighbors() function in Seurat. Nearest neighbour information was used to determine clusters of similar cells using the Louvain clustering algorithm ^40^ implemented in the FindClusters() function in Seurat. Clusters were identified across a range of resolutions (0.1, 0.15, 0.2, …, 1), and 0.4 was selected as the final resolution.

In the previous section, we had highlighted the absence of any detectable batch effects. As a sensitivity check, we inspected the distribution of batches across our clusters and the number of genes detected per batch within each cluster and found no clear evidence of batch effects.

#### Annotation of cell clusters

Cell clusters were determined using the Seurat clustering approach described above. Differentially expressed (DE) genes for each cluster were identified using the FindAllMarkers() function in Seurat. Only genes detected in at least 10% in either of the cluster of interest or all other cells not in the cluster of interest were included in differential expression analysis. Gene programs for each cell cluster were defined to include positively DE genes with a log_2_(fold change) > 0.25. Cell lineages were determined objectively by visually inspecting a dendrogram based on cosine similarities between gene programs using the pheatmap R package (version 1.0.13) ^41^.

Cell clusters were annotated based on overlap of highly DE genes with lists of known marker genes of different cell-types and sub-types. To simplify the process, gene symbols were appended to the DE genes in the gene programs using an identifier file queried from BioMart ^42,43^ on 26.10.2026. Furthermore, genes within gene programs were mapped to their respective human orthologs using a mapping file queried from BioMart on 26.10.2026.

#### Gene Ontology pathway enrichment analysis

Gene programs were tested for enrichment with Gene Ontology (GO) ^15,44^ biological processes. All genes in a gene program were considered for enrichment analysis using the enrichGO() function in the clusterProfiler R package (version 4.14.6) ^45^ and the org.Dr.eg.db annotation database (version 3.20.0) ^46^ within R. Enriched GO terms with a Bonferroni-adjusted p-value < 0.05 and q-value < 0.05 have been reported.

#### Cell-cell interaction analysis

Cell-cell communications were analysed using the CellChat R package (version 2.2.0.9001) ^47^. The CellChat R package includes database of known ligand-receptor relationships^48^. However, this database utilizes gene symbols. Hence, we substituted ensemble IDs in the processed count matrix with gene symbols prior to performing CellChat analyses. On several occasions, we observed many-to-many mapping of ensemble IDs to symbols. Cell-cell communications heatmap plots and network plots were visualised using inbuilt CellChat functions.

#### Reconstruction of cell differentiation trajectories

We used the slingshot R package (version 2.14.0) ^49^ to infer progression of osteoblast lineage cells across multiple differentiation stages and order them in pseudo-time. To achieve this, we restricted the analysis to only include cells belonging to the osteoblast lineage group and processed the filtered count matrix using the default setting of the slingshot() function. While we utilized our previous UMAP reductions for dimensionality reduction purposes, we left the “end.clus” and “start.clus” arguments as “NULL” (default) to allow for the function to infer multiple possible trajectories. The following parameters were specified: allow.breaks = FALSE extend = “n”, reweight = TRUE reassign = TRUE omega = 2.5.

### Spatial localisation of ontogenetic scales

#### Zebrafish Husbandry and Transgenic Lines

Zebrafish were maintained under standard husbandry conditions as previously described ^50^. Transgenic lines used in this paper, including their abbreviations and descriptions are listed in the Table below:

| **Name** | **Abbreviation** | **Description** | **Reference** |
|---|---|---|---|
| Tg(Ola.sp7:NLS-eGFP) | *sp7*:eGFP | GFP<sup>+</sup> Osteoblasts | <sup>51</sup> |
| TgBAC(*spp1*:mCherry)<sup>bsl374</sup> | *spp1*:mCherry | mCherry<sup>+</sup> Osteoblasts | <sup>52</sup> |
| Tg(*c-fms:GFP*) | *csfr1a*:GFP | *GFP*<sup>+</sup>Macrophages-like cells expressing *csf1ra* | <sup>53</sup> |
| Tg(*lck*:GFP) | *lck*:GFP | *GFP*<sup>+</sup> T cells | <sup>54</sup> |
| ET37:EGFP | ET37 | GFP<sup>+</sup> fibroblast-like cells | <sup>52,55</sup> |
| *Tg*(*cd4-1:mCherry*) | *cd4*:mCherry | mCherry<sup>+</sup> T cells & macrophages | <sup>53</sup> |
| Tg(*krt4*:GFP) | *krt4*:GFP | *GFP*<sup>+</sup> epithelial cells | <sup>56</sup> |
| *Tg(col10a1a:col10a1a-GFP)* | *Col10a1a*:GFP | Col10a1a+GFP fusion protein | <sup>57</sup> |
| Tg(*mpx:GFP*)i114 | *mpx*:GFP | *GFP*<sup>+</sup> Neutrophils | <sup>58</sup> |
| Tg(*mpeg1*:mCherry) | *mpeg*:mCherry | mCherry<sup>+</sup> Macrophages | <sup>59</sup> |

#### Scale Harvesting, Immunohistochemistry and Image Acquisition

Adult zebrafish were anaesthetised using 0.16 mg/ml tricaine (Sigma MS-222). Anesthetized fish were positioned on moist tissue inside a petri dish to restrict movement, and scales were collected from the midline of their flank using tweezers at ontogenetic and 9 days post-harvest timepoints. A subset of the harvested scales was immediately placed on a petri dish and imaged using a Leica MZ10 F Stereomicroscope at 5x, 6.3x and 8x magnification with filter sets appropriate for the transgenic. The remaining harvested scales were fixed in 4%PFA overnight at 4 °C for subsequent immunohistochemistry.

For immunohistochemistry, following fixation, samples were washed 3 x for 10 min in PBS-Tx (0.2% PBS with Triton X-100). The samples were then dehydrated in an increasing methanol series (25%, 50%, 75%, 100%) and stored overnight at −20 °C. Samples were then washed 3x for 15 min in PBS-Tx and rehydrated in reverse methanol series (100%, 75%, 50%, 25%) prior to permeabilization for 30 minutes at 37°C in Proteinase K (P5568, 1:1000, Sigma-Aldrich) diluted in PBS-Tx, or 20 minutes in 100% Acetone at −20 °C (for Acetylated Tubulin). Samples were then washed 3 x for 10 min in PBS-Tx and blocked for 2.5-3 hours at Room Temperature (RT) in 5% Horse Serum in PBS-Tx. Following blocking, samples were incubated in primary antibodies diluted in 5% Horse Serum in PBS-Tx overnight. Primary antibodies included anti-GFP (ab13970, 1:500, Abcam), anti-mCherry (M11217, 1:300, Invitrogen), anti-Tubulin, Acetylated (T6793, Sigma). Next day, samples were washed 6 x for 10 min in PBS-Tx on a gentle rocker and blocked for 2-3 hours at RT in 5% Horse Serum in PBS-Tx. Following this, samples were incubated in Alexa-Fluor secondary antibodies (1:500, Invitrogen) diluted in 5% Horse Serum in PBS-Tx overnight with gentle agitation. Following day samples were washed 3 x for 10 min in PBS-Tx and then stained with DAPI diluted in PBS-Tx for 20 minutes at RT. Samples were then washed 3 x for 10 min in PBS-Tx and stored at 4°C prior to flat mounting in 1% low melting point agarose for confocal imaging. Confocal imaging was carried out using the 10x Dry lenses on the Leica SP8 AOBS tandem scanner confocal microscope on a Leica DMI6000 inverted epifluorescence microscope and the Leica Stellaris LIAchroic tandem scanner confocal microscope on a Leica DM6 CS upright epifluorescence microscope. 3D renders of tile-scan z-stack images of scales were created using IMARIS (version 7.6.5).

### Enrichment tests for DE genes from regenerating scales

Hypergeometric tests were performed to investigate whether DE genes from bulk-sequencing of regenerating scales were over-represented (i.e., enriched) in our gene programs. Bulk-sequencing data on regenerating scales was obtained from a previously published dataset ^11^. Two sets of DE genes were identified based on the following criteria: −0.5 > log_2_(fold change) > 0.5 and p-value < 0.05 (set 1), and −1.25 > log_2_(fold change) > 1.25 and FDR-adjusted p-value < 0.05 (set 2). Set 1 includes 861 down- and 1338 up-regulated genes, while set 2 includes 89 down- and 514 up-regulated genes.

Enrichment tests were restricted to zebrafish protein coding genes based on the BioMart^42,43^ gene identifier file mentioned previously. A background population of 30,153 zebrafish protein-coding genes (unique Ensembl IDs) was used for all enrichment tests. Enrichment tests were performed using the testSeuratClusterEnrichment() function in the gRaphiaExtra R package (version 0.26.9) ^60^. Gene programs were considered enriched if their p-values passed our Bonferroni-adjusted threshold.

### Enrichment tests for human rare skeletal dysplasias

Hypergeometric tests were performed to investigate whether human rare skeletal dysplasia genes were over-represented within our gene programs. The ISDS Nosology and classification of genetic skeletal dysplasia database was used as empirical evidence for enrichment analysis^22^. The database includes lists of skeletal dysplasia genes categorized into 41 groups based on phenotypic manifestation.

Enrichment tests were restricted to zebrafish protein-coding genes with human orthologs based on the BioMart^42,43^ ortholog mapping file mentioned previously. Each of the 41 dysplasia groups were separately considered for enrichment analysis. A background population of 14,036 zebrafish-human protein-coding orthologs (unique Ensembl IDs) was used for all enrichment tests. Enrichment tests were performed using the testSeuratClusterEnrichment() function in the gRaphiaExtra R package (version 0.26.9) ^60^. Gene programs were considered enriched if their p-values passed our Bonferroni-adjusted threshold.

### Enrichment tests for human eBMD-associated genes

Enrichment tests were performed to investigate whether our gene programs had an over-representation of genes associated with estimated bone mineral density (eBMD). A list of eBMD-associated genes was obtained from the latest publicly available human genome-wide association study (GWAS) of heel ultrasound-derived eBMD score. The eBMD GWAS is discussed in detail elsewhere^12^.

Enrichment tests were restricted to zebrafish genes that mapped to human orthologs based on the BioMart^42,43^ gene identifier and ortholog mapping files discussed earlier. MAGMA (version 1.10) ^24^ gene-set analyses were performed, and gene programs were considered enriched if their p-values passed our Bonferroni-adjusted threshold. Additionally, we performed MAGMA conditional analyses and post-hoc analyses to check for robustness of our primary results^25^.

### Analysis of approved drug targets and small-molecule targets

#### Hypergeometric tests

Hypergeometric tests were performed to investigate whether drug targets were over-represented within our gene programs. We queried disease-target data with ICD-11 identifiers on 04.08.2026 from the therapeutic target database (TTD) ^26^ (https://ttd.idrblab.cn/full-data-download). The database lists 2383 unique drug targets (including phase 1/2/3, approved, discontinued, or terminated) for diseases with ICD-11 codes. We first grouped these codes into the 26 ICD-11 chapters (https://icd.who.int/en/). Additionally, several drug targets appeared to be proteins or enzymes. These were mapped to their encoding genes autonomously using a large-language model and curated manually. We then used this processed data to investigate over-representation of approved drug targets in our gene programs.

Enrichment tests were restricted to zebrafish protein-coding genes with human orthologs based on the BioMart ortholog mapping file mentioned previously. Each of the 26 ICD-11 chapters were separately considered for enrichment analysis. A background population of 14,023 zebrafish-human protein-coding orthologs (unique symbols) was used for all enrichment tests. Enrichment tests were performed restricting to approved targets only. Lastly, enrichment tests were re-analysed while filtering the list of drug targets to those that were also associated with eBMD based on the GWAS mentioned earlier. ^12^

#### Gene lookups

As a complementary analysis, we investigated the inclusion of genes encoding targets of FDA approved drugs and targets known to bind to small molecules. Lists of target genes were queried from the PHAROS^32^ database (https://pharos.nih.gov/targets) on 31.07.2026. This database includes lists of human genes classified as Tclin (approved drug targets, n=704) and Tchem (targets known to bind to small molecules with high potency, n=1903). Targets lacking protein-coding orthologs in zebrafish were excluded from the analysis. The remaining sets of 575 Tclin and 1566 Tchem human-zebrafish protein coding orthologs were used for investigating the presence of target genes in our gene programs. Again, analyses were re-performed while filtering the Tclin and Tchem lists to eBMD-associated genes based on GWAS.

## Data availability

ScRNA-seq raw data will be deposited in the GEO database and made available upon publication. All other data are available from the corresponding authors upon reasonable request.

## Code availability

ScRNA-seq was analysed using the Seurat software (https://satijalab.org/seurat/). Code for constructing cell type clusters, trajectories and gene programs from scRNA-seq will be made available upon publication.

## Acknowledgements

We would like to thank Mathew Green and technical staff from the University of Bristol’s Animal Scientific Unit for providing zebrafish husbandry. We also thank the staff of the Wolfson Bioimaging Facility for imaging support. We further thank Carran Johal for his assistance with the project.

## Author contributions

D.J.M.B, A.K.L, C.H and J.P.K conceived the study. K.A.F, R.S, N.R.D, J.D.S, R.C.C, A.K.L, C.H and J.P.K and designed experiments. J.D.S. and J.P.K. isolated cells from zebrafish scales for scRNA-seq. K.A.F, N.R.D and J.P.K performed scRNA-seq data analysis and integrated with data from gene-mapping and pharmacological databases. R.S performed spatial localisation experiments and integrated bulk and single cell scRNA-seq data. B.M., P.I.C., D.J.M.B provided expert guidance and feedback on experimental design, analysis and interpretation of results. Y.Z integrated data into the gene prioritisation web tool. K.A.F, R.B, N.R.D, A.K.L, C.H and J.P.K. wrote the manuscript. All authors reviewed and revised the manuscript.

